# Dog–Human Major Histocompatibility Complex Class I Antigen-Presentation Equivalence

**DOI:** 10.64898/2026.12.24.776666

**Authors:** Zhihan Zhang, Mengyuan Zhang, Sixiang Zhang, Saghar Kaabinejadian, Hooman Yari, Yiming Ren, Xiang Liu, Yanjun Lyu, Dajiang Zhu, Guo-Wei Wei, William H. Hildebrand, Shaying Zhao

## Abstract

Animal models of antigen-specific cancer immunotherapy require an understanding of how major histocompatibility complex class I (MHC-I) peptide selection translates across species. In this study, we systematically integrated publicly available MHC-I-presented peptides across species and applied multilevel quality control. The final motif analysis included 208 MHC-I alleles from humans (174), dogs (14), and several other species. Clustering of allele-specific 9-mer peptide ligands across species revealed that MHC-I alleles group by their peptide-binding specificity and established MHC-I supertypes, rather than by species, indicating cross-species equivalence in MHC-I antigen presentation. However, this cross-species functional equivalence cannot be reflected by 1D amino acid sequence homology, as sequence-based clustering groups the alleles by species, rather than by their peptide-binding specificities. By contrast, clustering based on experimental and predicted structures of peptide/MHC-I complexes (pMHC-I) groups the alleles in a pattern that is largely consistent with their peptide-binding specificities. Moreover, an initial comparison between human and canine melanoma immunopeptidomes also revealed shared cleavage-context patterns. These findings support dog-human functional equivalence in MHC-I antigen presentation, which likely originates from conservation of 3D molecular interaction, rather than 1D sequence conservation. Our study further supports the relevance of canine models for antigen-specific cancer immunotherapy.

## Introduction

Immunotherapy has transformed the treatment landscape of multiple cancers through strategies including immune checkpoint blockade, adoptive T-cell therapy and cancer vaccines^1–3^. However, the ability of these therapies to elicit effective and durable antitumor responses depends substantially on whether tumor antigens are processed, presented and recognized by T cells^4,5^. Peptides generated from intracellular proteins through proteolytic processing are presented on the cell surface by MHC-I molecules for recognition by CD8 T cells^6,7^. Antigen processing, peptide–MHC-I binding specificity and MHC-I allelic diversity collectively determine the repertoire of peptides ultimately presented^8^. Consequently, the development of neoantigen vaccines, TCR-based therapies and other T-cell-directed treatments requires an accurate understanding of the principles governing MHC-I antigen presentation^4^. Evaluating the safety and efficacy of these approaches also requires animal models that capture tumor heterogeneity, host immune status and MHC-I polymorphism^9^. Mouse models have provided an essential foundation for cancer immunology research; however, commonly used models often have relatively homogeneous genetic backgrounds, and some rely on experimentally induced or transplanted tumors, limiting their ability to reproduce natural tumor evolution, host immune heterogeneity and clinical treatment settings^10^.

Pet dogs with spontaneous cancers provide a complementary translational model bridging conventional experimental systems and human clinical studies^11,12^. Tumors arise naturally in pet dogs with intact immune systems and genetically heterogeneous backgrounds, and dogs share many aspects of their living environment with humans^13^. Several canine cancers exhibit clinical behavior and histopathological features similar to those of their human counterparts^14^. Human and canine tumors also share multiple oncogenic hotspot mutations^15^, while approximately 80% of the hypervariable positions in canine MHC-I overlap with corresponding positions in human MHC-I^16^. These characteristics allow naturally occurring canine cancers to complement conventional laboratory models and provide a comparative oncology platform for therapeutic research benefiting both species^17^.

Critically, for antigen-specific immunotherapy, the relevance of canine models depends in part on whether canine and human MHC-I molecules present peptides according to comparable functional principles. However, there currently lack a systematic, unbiased, and stringent study that examines the relationship between experimentally characterized MHC-I alleles from human, canine, and other species. We set to address this deficiency by conduct the study described below.

## Results

### Quality control and harmonization of MHC-I immunopeptidome data

To establish a high-confidence peptide dataset for cross-species comparisons of MHC-I molecules, we integrated data from the Immune Epitope Database (IEDB)^18^ with monoallelic datasets reported in a previous study^19^. The initial collection comprised 3,639,149 peptide records from 3389 studies, representing 22 species, 438 MHC-I alleles and 26 assay types. Mass spectrometry-based MHC ligand elution assays accounted for 3,415,335 records (93.8%), whereas peptide–MHC binding assays accounted for 220,857 records (6.1%). Structural, sequencing and T-cell-based assays collectively represented less than 0.1% of the initial data.

We first applied record-level quality control to retain positive, unmodified peptides composed of canonical amino acids that were restricted by naturally occurring MHC-I molecules. This step removed 1,553,398 peptide records, 1,345 studies and 54 alleles, leaving 2,085,751 records from 2,044 studies representing 22 species and 384 alleles for dataset-level quality control (Fig. 1A).

**Figure 1.**
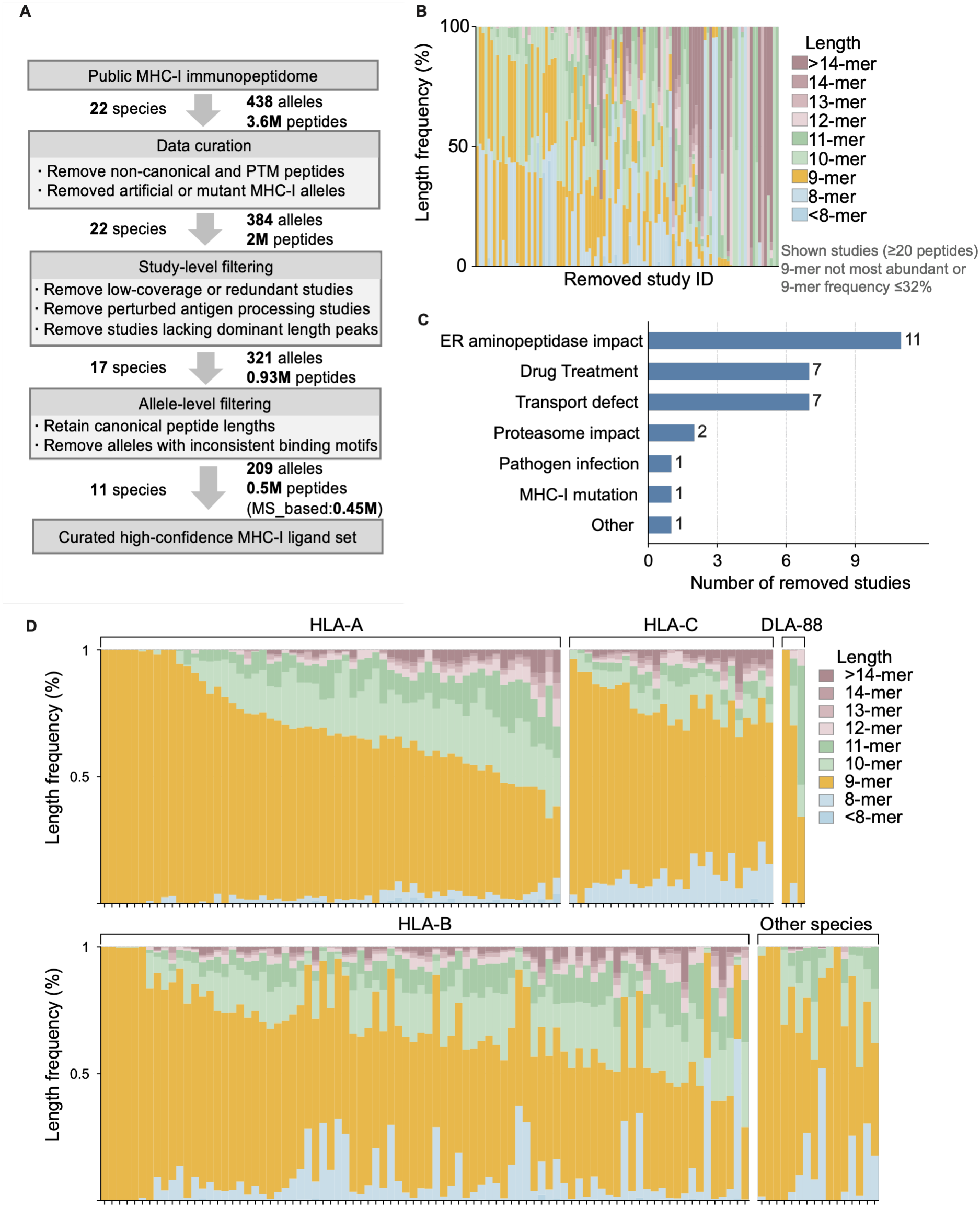
Collection and quality control of MHC-I immunopeptidomics data. (A) Workflow for the download and quality control of MHC-I immunopeptidomics data. The numbers of retained species, alleles and peptides after each quality control step are indicated. (B) Stacked bar plot showing the peptide-length compositions of excluded studies containing at least 20 peptide records. Each bar represents one excluded study and shows the proportion of peptides of each length, illustrating the peptide length distribution patterns of studies filtered out based on aberrant 9-mer proportion features. (C) Bar plot summarizing the categories of excluded studies during study-level quality control based on experimental design features identified from the original publications. The plot shows the number of removed studies in each category that could substantially affect the composition of naturally presented MHC-I ligands. (D) Stacked plot showing peptide length compositions across different MHC-I alleles after basic quality control and study-level quality control, followed by merging and deduplication by allele. Each bar represents one allele and shows the proportion of peptides of different lengths.

Because enrichment of 9-mer peptides is a characteristic feature of most conventional MHC-I peptide studies^8,20^, we next examined the proportion of 9-mers in each study. The distribution of 9-mer proportions was bimodal, with a local minimum of 32% separating the two modes. We therefore applied three dataset-level criteria: each dataset was required to contain at least 20 peptide records, 9-mers had to constitute the most abundant peptide length, and the proportion of 9-mers had to exceed 32%. Among studies containing at least 20 peptide records, those that failed the peptide-length criteria exhibited distributions that deviated from conventional MHC-I profiles, including distributions dominated by 8-mers, 10-mers, 11-mers or peptides longer than 14-mers (Fig. 1B). Application of these length-based and minimum peptide count criteria excluded 1,519 studies comprising 129,541 peptide records.

To identify experimental perturbations that could not be detected from peptide-length distributions alone, we manually reviewed the publications associated with the remaining studies. We excluded studies specifically designed to investigate alterations in ERAP/ERAAP activity, proteasomal processing or peptide transport, as well as studies involving drug treatment, pathogen infection, MHC-I mutation or other interventions expected to substantially alter the composition of MHC-I-associated peptides^21–25^ (Fig. 1C). Although suitable for their original experimental purposes, these studies were not considered representative of the reference peptide repertoire required for the present analysis. Manual review resulted in the exclusion of an additional 30 studies comprising 47,902 peptide records.

Following record- and study-level quality control, peptide data were merged by allele and deduplicated within each allele, yielding 931,024 nonredundant allele–peptide associations across 17 species and 321 MHC-I alleles. One dataset was annotated only as Saha class I in the database. Four candidate Saha alleles at 4-digit resolution were identified by manually reviewing the genotyping results reported in the source publication^26^ and peptides were subsequently assigned to these alleles using the integrated assignment procedure. The majority of alleles were dominated by 9-mer peptides. After merging and deduplication, only HLA-B*18:03, HLA-B*44:27, HLA-B*44:28, HLA-B*52:01, HLA-B*57:02, DLA-88*508:01, H-2Kᵇ and Patr-A*09:01 were dominated by a different peptide length. The predominance of 8-mers for H-2Kᵇ was consistent with its previously reported ligand-length preference^27^. Several HLA-B and HLA-C alleles contained relatively high proportions of 8-mers, whereas relatively high proportions of 10-mers were observed for several HLA-A and HLA-B alleles, consistent with previously reported locus-associated differences in HLA-I ligand-length distributions^8^ (Fig. 1D). Manual examination of the studies contributing Patr-A*09:01 and DLA-88*508:01 identified no clear experimental perturbations that could account for their atypical peptide-length distribution^28–31^. Given the limited availability of nonhuman MHC-I data, we retained these alleles as a documented exception and evaluated their influence on the robustness of subsequent analyses.

### Motif deconvolution removes low-confidence peptides

Record- and study-level quality control removed data with explicit annotation issues, atypical global peptide-length distributions or substantial perturbations arising from specific experimental interventions. However, these procedures could not determine whether peptides assigned to the same allele formed a motif consistent with the binding specificity of that allele. We therefore used motif deconvolution to evaluate binding patterns within allele-specific peptide sets, as this approach can resolve multiple binding specificities and separate motif-consistent ligands from motif-inconsistent background peptides in immunopeptidomic data^32,33^. A well-supported allele-specific peptide set would be expected to produce a biologically plausible binding motif with well-defined anchor preferences, whereas mutually inconsistent motifs could indicate mixed MHC restrictions or technical artifacts, such as tryptic contamination^34,35^.

We stratified the 8–14-mer peptides associated with the 321 alleles by length and performed motif deconvolution separately for allele–length datasets containing at least 50 peptides, covering a total of 207 alleles. The number of motifs identified varied across peptide lengths. The 9-mer datasets most frequently yielded a single dominant motif, with only 14 allele-specific datasets (7%) yielding multiple motifs (Fig. 2A). Given that 9-mers were the most abundant peptide length in the overall dataset and most frequently yielded a single motif, subsequent manual motif review was restricted to the 9-mer data.

**Figure 2.**
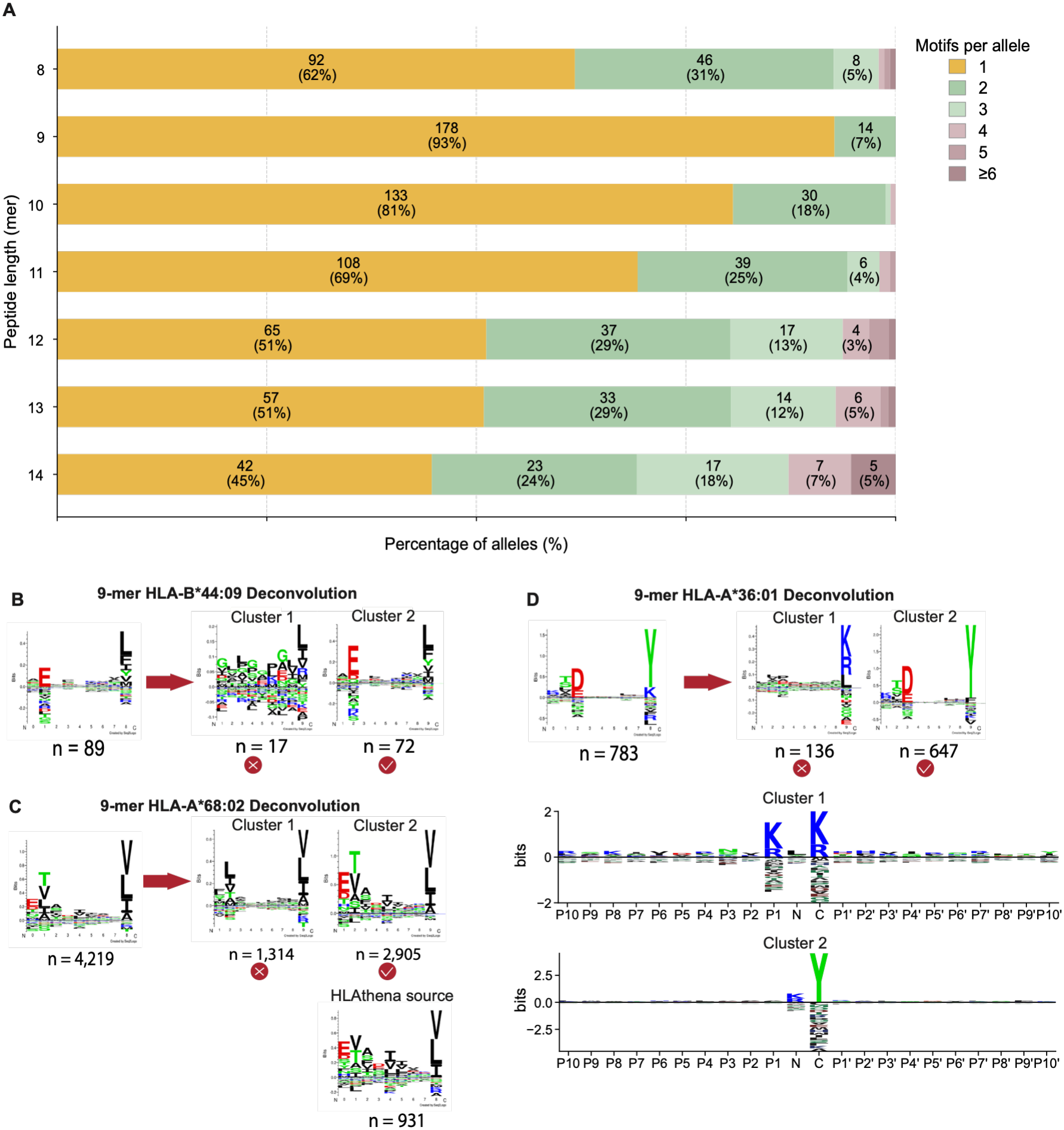
Identification and filtering of unreasonable immunopeptidome sets based on motif deconvolution. (A) Motif deconvolution was performed separately for different peptide length groups (8–14 mers) for each allele after basic quality control and study-level quality control. The plot shows the proportional distribution of alleles with different numbers of deconvoluted motifs in each peptide length group. Among 9-mer datasets, only 14 alleles (7%) showed multiple motifs, indicating that 9-mer data were overall the cleanest and most suitable for downstream analyses. (B–D) Three criteria used for manual filtering of unreasonable motifs. (B) Removal of motifs lacking canonical MHC-I anchor features after deconvolution, particularly clusters without clear anchor preference at P2 and P9. (C) Removal of clusters whose motif logos were inconsistent with previously published single-allele motif characteristics. (D) For motifs showing lysine (K) or arginine (R) preference at the C-terminal anchor position (P9), the first upstream amino acid at the N terminus of the source sequence was further examined for K/R enrichment to identify and exclude clusters potentially arising from tryptic contamination.

Because the presence of multiple motifs did not necessarily indicate insufficient data quality, we manually reviewed all deconvoluted 9-mer clusters according to three criteria. A cluster was classified as low confidence if it lacked an MHC-I-compatible anchor pattern, particularly clear residue preferences at P2 and P9^8,36^; was inconsistent with an independently reported monoallelic motif for the same allele^8^; or exhibited sequence-context evidence of potential tryptic cleavage^33^. For clusters enriched for lysine or arginine at P9, we additionally examined the residue immediately preceding the ligand N terminus in the source protein. Concurrent enrichment of C-terminal lysine or arginine and lysine or arginine at the N-flanking position was considered evidence of potential tryptic generation. This review identified two clusters lacking well-defined anchor preferences, six clusters inconsistent with published monoallelic motifs and two clusters exhibiting potential tryptic cleavage signatures. For one allele that yielded two motifs, both were consistent with previously reported monoallelic profiles and were therefore retained (Fig. 2B–D).

Following 9-mer motif-level quality control, 11 species, 209 alleles and 504,326 nonredundant allele–peptide associations were retained, of which 453,011 (89.8%) were derived from mass spectrometry-based MHC ligand elution assays.

### Integrated genotyping and motif analysis assigned peptides to specific individual alleles in multiallelic samples

Canine MHC-I reference motifs available for comparisons across alleles and species remain limited. To construct a canine MHC-I motif reference set using consistent criteria, we integrated canine motifs retained after quality control of public database data, previously published monoallelic reference motifs^37^, and in-house multiallelic canine immunopeptidomics datasets. For the multiallelic samples, we reassigned peptides to alleles by combining genotyping, binding prediction^38,39^ and motif deconvolution^32,34^.

We analyzed MHC-I immunopeptidomes from six dogs with cancer and one canine-derived cell line. Candidate DLA-I alleles for each sample were identified using RNA-seq/KPR^40^ and Sanger sequencing and evaluated across the available tissue sources. These genotyping results restricted the set of candidate alleles considered in subsequent peptide-to-allele assignment.

When the computational methods produced discordant assignments, we further compared the motif characteristics, binding predictions and available independent experimental evidence supporting each candidate assignment. Such as the Bogey sample, genotyping identified three candidate DLA-88 alleles: DLA-88*006:01, DLA-88*017:01 and DLA-88*003:02. The published monoallelic motif for DLA-88*003:02 provided an independent reference for resolving one motif, thereby reducing the remaining assignment problem to two motifs and two candidate alleles. We then further evaluated these candidate assignments using results from multiple motif deconvolution methods and binding predictions, and used structural modelling^41^ and interaction-energy calculations^42^ to distinguish between the final two motif–allele pairings.

The resulting canine MHC-I reference set comprised 14 motifs: three motifs obtained from IEDB and retained after the quality-control procedures described above, five previously published reference motifs, one motifs for which the integrated analysis supported allele assignments different from those originally reported, and five motifs newly assigned from the in-house multiallelic dataset (Fig. 3A–D).

**Figure 3.**
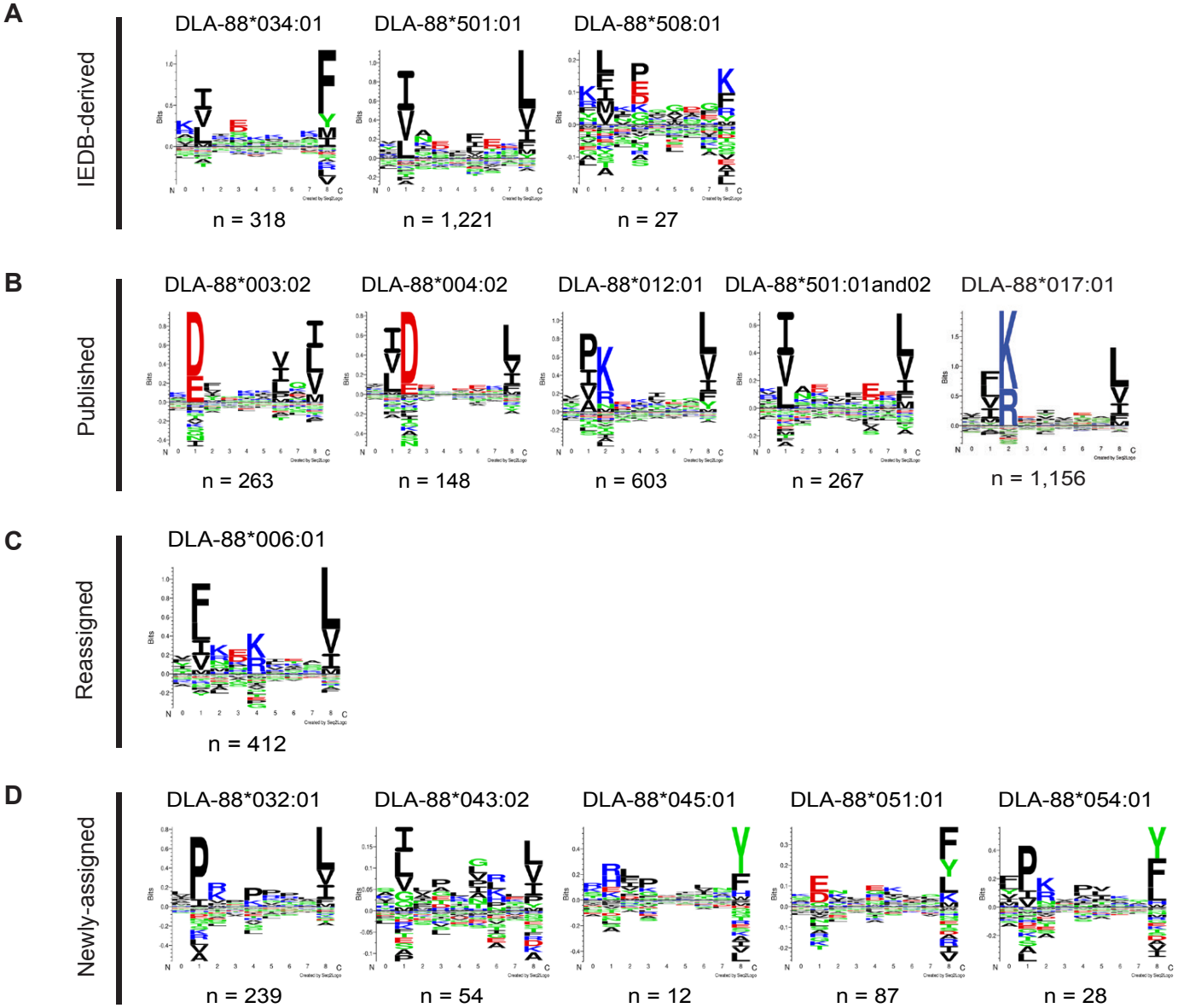
Sources and allele assignments of canine MHC-I peptide-binding motifs. Canine MHC-I motifs included in the reference set are shown, grouped by source and assignment category. (A) Three canine MHC-I motifs derived from IEDB and included in the reference set. (B) Five previously published canine MHC-I motifs included as reference motifs. (C) One canine MHC-I motifs for which our analysis supported allele assignments different from those reported previously. (D) Five newly assigned canine MHC-I motifs identified from the in-house canine dataset.

### MHC-I alleles across species share peptide-binding specificities consistent with human supertypes

To determine whether MHC-I alleles across species share peptide-binding specificities, we converted the quality-controlled allele-specific 9-mer motifs from all included species into position-specific physicochemical profiles^43^ and performed hierarchical clustering based on pairwise Pearson correlations between alleles. After restricting the analysis to MHC-I alleles represented by at least 50 quality-controlled 9-mer peptides, we included 208 MHC-I alleles from 10 species. These comprised 174 HLA-I alleles, 14 DLA-88 alleles, 8 non-human primate alleles, 5 murine H-2 alleles and 7 alleles from four additional mammalian species. The 208 alleles were organized into nine motif clusters by jointly considering the dendrogram topology, blocks of significant pairwise correlations and shared anchor preferences. These nine groups were annotated by comparison with previously reported HLA-I supertype assignments^44^ (Fig. 4A). Additional clusters were not assigned supertype labels because their constituent alleles were not covered by the published HLA-I supertype classifications used for annotation. Across the nine supertype-related groups, the median within-group correlation coefficient was 0.667, and 88.3% of within-group allele pairs remained significant after multiple-testing correction (q < 0.05). Across the full dendrogram, non-human MHC-I alleles were broadly interspersed among HLA-I alleles rather than segregating collectively by species. Non-human alleles were represented in all nine supertype-related groups, with the 14 DLA-88 alleles occupying eight of these groups. Additional non-human alleles also occurred in clusters without published supertype annotations.

**Figure 4.**
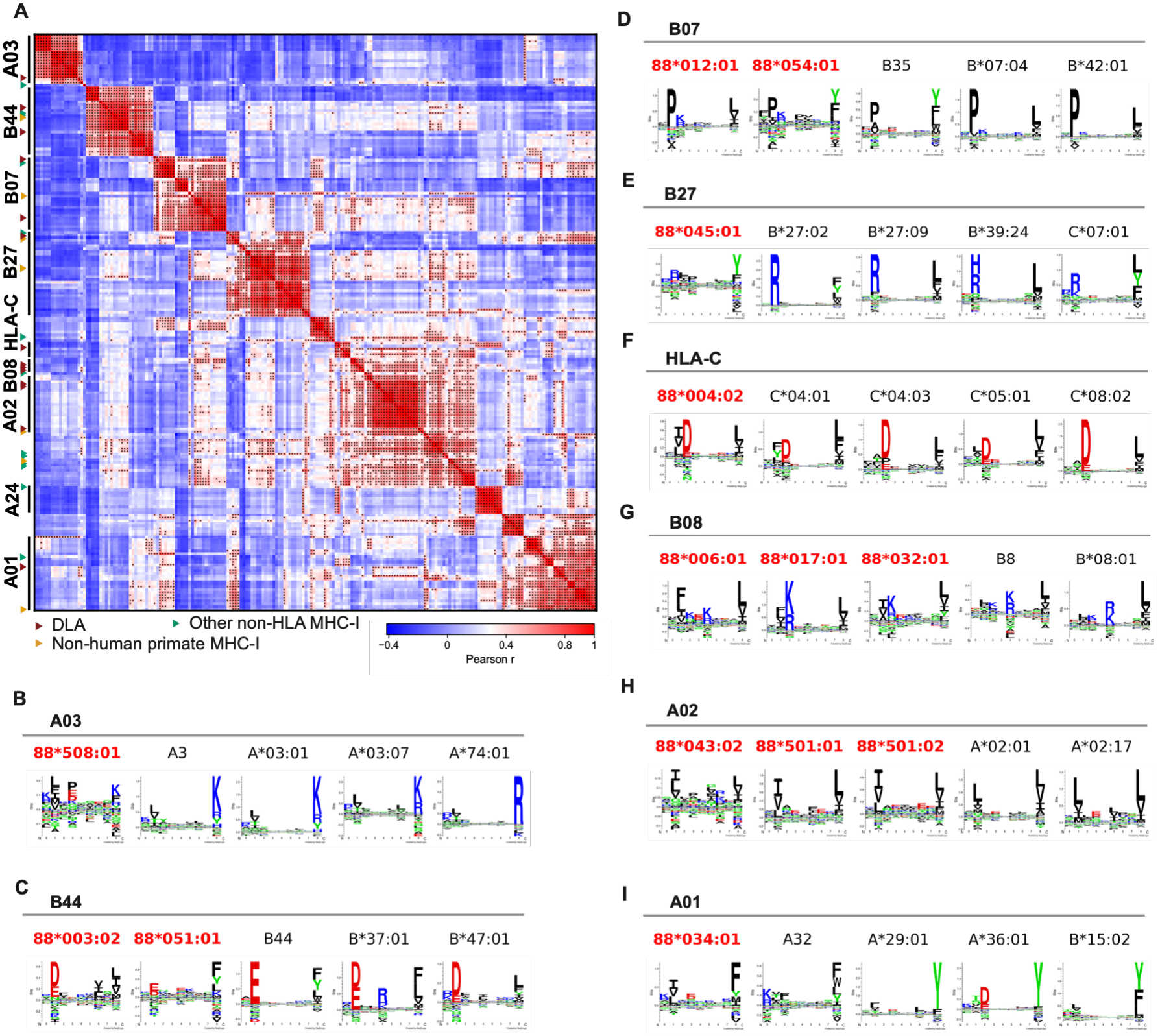
Clustering results of MHC-I binding supertypes across species. (A) Pairwise Pearson similarity heatmap constructed from single-allele 9-mer immunopeptidomics data from MHC-I alleles across species. Color intensity represents the magnitude of the Pearson correlation coefficient. Cells marked with an asterisk indicate allele pairs whose correlations reached the significance threshold after multiple-testing correction. Group labels on the y-axis correspond to previously reported human supertypes. Red triangles indicate canine DLA alleles, yellow triangles indicate non-human primate MHC-I alleles and green triangles indicate other non-human MHC-I alleles. (B–I) Motif logos of representative alleles within human supertype clusters that include canine alleles. Canine alleles are shown in red. For clarity, only representative human alleles from each supertype are shown.

The clustering broadly recapitulated the major motif characteristics of established HLA-I supertypes^44^ while retaining fine-scale variation within individual supertypes. For example, alleles in the A03 group generally preferred positively charged K or R at PΩ, although their relative preferences for these two residues varied. A subset of alleles represented by HLA-A*33:01 additionally displayed a secondary preference for the acidic residues D and E at P1. Within the A01 group, HLA-A*01:01 and HLA-A*26:01 both showed preferences for polar residues at P2 and aromatic hydrophobic residues at PΩ, together with additional preferences for acidic residues at P1 or P3, respectively. By contrast, HLA-A*29:02 displayed a weaker preference at P2 but a pronounced preference for Y at PΩ.

The motif-based grouping of some alleles differed from their previously reported supertype assignments. Several alleles previously assigned to the B58 or B62 supertypes were placed within the A01 group in our analysis but retained its principal physicochemical features, including the use of polar residues at P2 and a preference for aromatic hydrophobic residues at PΩ. Their differences from canonical A01 alleles primarily involved the identities of the preferred polar residues and the strength of the PΩ preference. Similarly, alleles in the B27 group consistently preferred R or H at P2 but could be further distinguished by their preferences for aromatic or aliphatic hydrophobic residues at PΩ. This group also contained four HLA-C alleles with the same preference for a positively charged residue at P2 and similar hydrophobic preferences at PΩ, indicating that motif-defined binding similarity is not strictly constrained by conventional HLA loci or previously assigned supertype labels (Fig. 4B–I).

Having established that these groups captured the principal motif characteristics of HLA-I, we next examined the positions of MHC-I alleles from nine non-human species within this binding-specificity space. Non-human alleles were represented in all nine supertype-related groups and were generally interspersed with HLA-I alleles displaying similar anchor preferences. Of the 34 non-human alleles included in the analysis, 26 were distributed across all nine supertype-related groups. The 14 DLA-88 alleles occupied eight of these groups, whereas the A24 group contained the murine allele H-2K^d^ but no DLA-88 allele. Each of the 26 non-human alleles assigned to these groups showed a significant positive correlation with its most similar within-group HLA-I allele (Pearson r = 0.573–0.957; adjusted q ≤ 0.00230). The remaining eight non-human alleles occurred in additional motif clusters whose constituent alleles were not covered by the published HLA-I supertype classifications used for annotation. Non-human MHC-I alleles were distributed across multiple HLA-I clusters throughout the dendrogram. Thus, the correspondence with HLA-I peptide-binding specificity extended across multiple mammalian lineages rather than being restricted to canine MHC-I.

### Sequence clustering separates human from non-human MHC-I alleles

We next examined whether the cross-species functional correspondence observed at the motif level was also reflected in MHC-I primary sequence. The analysis was restricted to the subset of 4-digit alleles included in the motif-based analysis for which an unambiguous allele-specific sequence could be resolved could be resolved across the aligned α1–α2 domains, resulting in a subset of 190 alleles from 10 species. We assessed four sets of sequence positions: the complete 182-residue α1–α2 domains, the 34-residue NetMHCpan pseudosequence^39^, 61 DIVAA positions^16^ and 27 positions shared between the DIVAA set and residues contacted within 4 Å of the ligand. For each position set, allele relationships were evaluated using BLOSUM62-based sequence similarity (Fig. 5A–D) and residue physicochemical similarity^8^.

**Figure 5.**
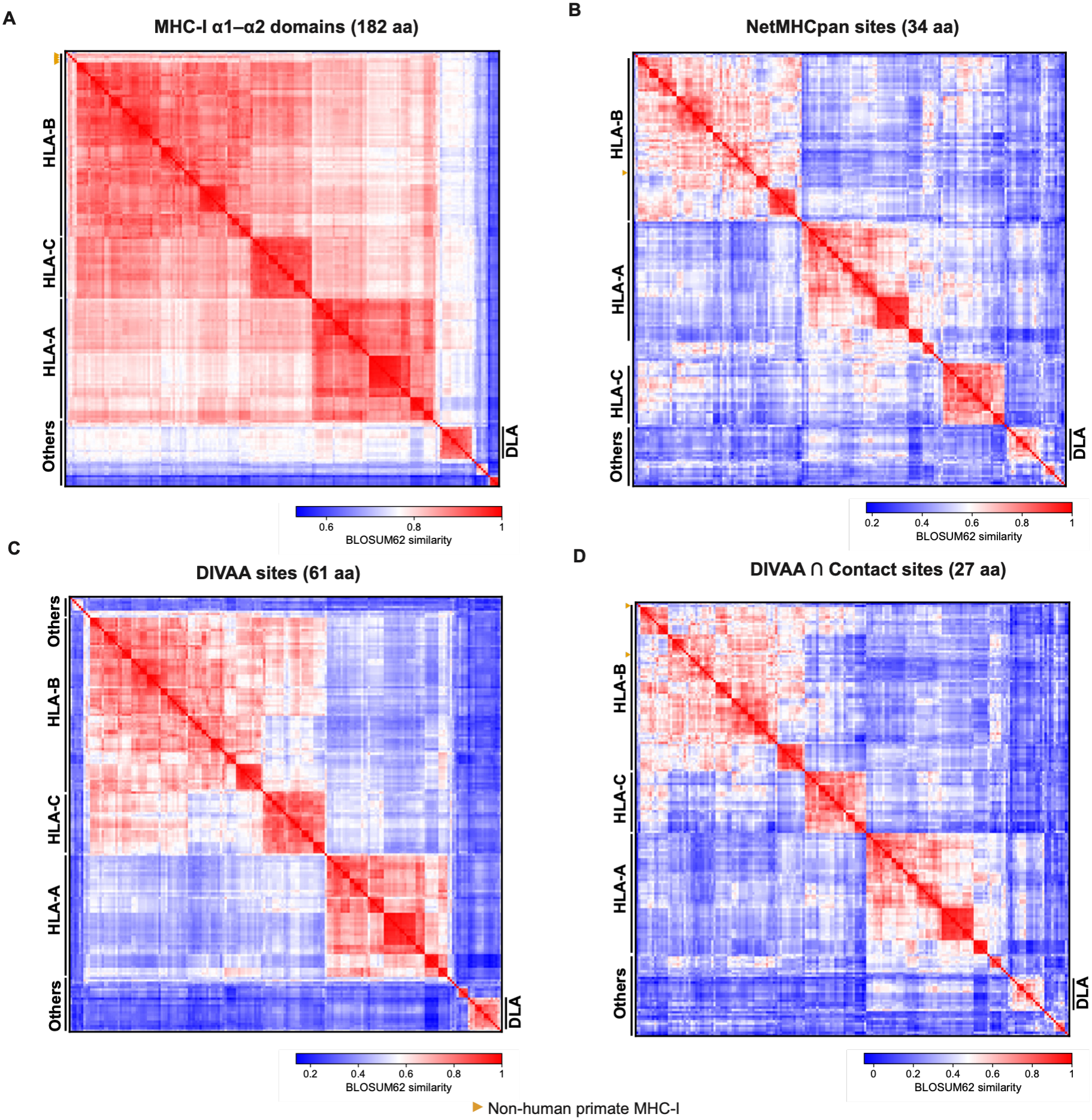
Sequence-based clustering of MHC-I alleles across species. (A–D) Pairwise BLOSUM62 similarity heatmaps for four sets of MHC-I positions:(A) the aligned α1–α2 domains (182 residues), (B) the NetMHCpan pseudosequence (34 positions), (C) the DIVAA positions (61 positions) and (D) the intersection of the DIVAA positions and peptide-contacting positions identified from crystallographic pMHC-I structures (27 positions). Color intensity represents normalized BLOSUM62 similarity. Axis labels indicate MHC-I loci or allele groups in the clustered order. Yellow triangles indicate non-human primate MHC-I alleles.

Across the eight analyses, sequence-based clustering was dominated by species-associated and locus-associated organization. HLA-A, HLA-B and HLA-C alleles generally formed recognizable locus-level blocks, whereas most non-HLA MHC-I alleles occupied branches separate from HLA-I. Across the eight resulting dendrograms, dendrogram purity ranged from 0.914 to 0.996 for HLA loci, compared with 0.472–0.552 for motif-defined supertypes within human HLA-I. Across the 190 alleles, dendrogram purity for motif-defined supertypes ranged from 0.374 to 0.434. None of the four position sets, including the more restricted NetMHCpan, DIVAA and DIVAA–contact sets, fully reproduced the nine motif-defined supertype-related groups.

Non-human primate alleles represented the principal exceptions to the overall species-associated separation. Mafa-A1*063:01 clustered within an HLA-B branch in three analyses. Mamu-A1*001:01 and Mamu-A1*002:01 were each placed within HLA-I branches in three analyses, clustering once with HLA-B and twice with HLA-A. However, their association with specific HLA-A or HLA-B branches varied across position sets and residue representations. Another cross-species placement, H-2K^d^, entered an HLA-A branch only in the physicochemical analysis of the NetMHCpan positions.

Thus, neither complete α1–α2-domain sequences nor sequence features restricted to established or structurally defined peptide-binding positions were sufficient to recapitulate the cross-species organization of motif-defined peptide-binding specificity.

### Structural topology better reflects cross-species MHC-I peptide-binding specificity

Because sequence-based representations did not reproduce the cross-species motif relationships, we next examined whether these relationships were reflected at the structural level. We initially retrieved 1,376 experimentally determined pMHC-I structures from the Protein Data Bank. After quality control based on allele identification, sequence and coordinate completeness, structural quality, peptide–MHC contact and redundancy at the allele–peptide level, 489 structures representing 47 MHC-I alleles from 6 species were retained. To extend structural coverage beyond alleles with available experimental structures, we additionally generated AlphaFold 3 models for 190 alleles from 10 species using one immunopeptidomics-supported 9-mer ligand per allele. We compared experimental and predicted structures using three complementary representations: (i) pairwise RMSD between residue heavy-atom centroids at a common set defined by the union of peptide-contacting MHC-I positions; (ii) cosine distance between ESM3 structure embeddings pooled over the same position set; and (iii) Frobenius distance between topology-based representations of the peptide–MHC interface (Fig. 6A–F).

**Figure 6.**
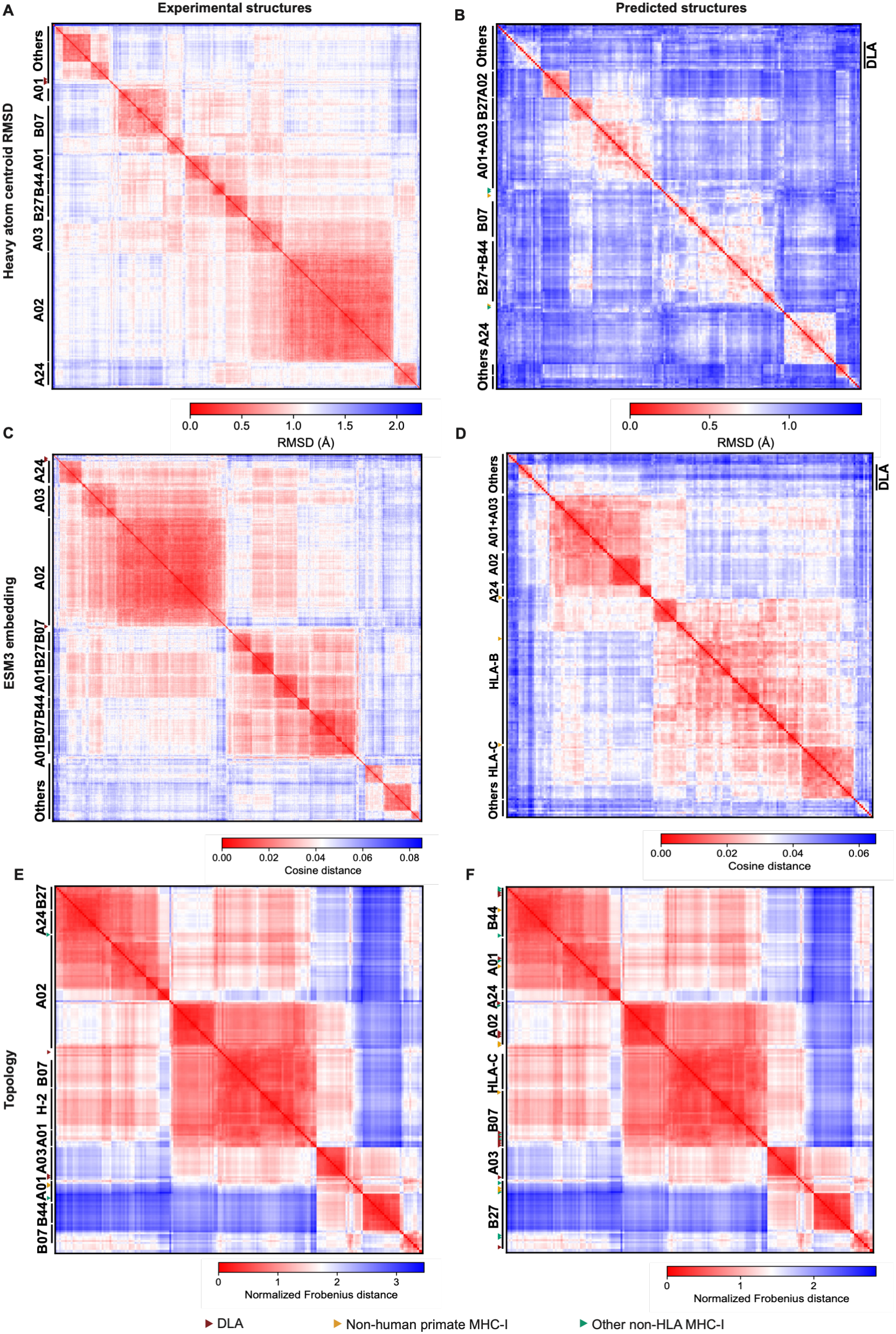
Clustering of MHC-I alleles using experimental and predicted pMHC-I structures. (A–F) Heatmaps of pairwise distances between MHC-I alleles based on 489 experimental pMHC-I structures representing 47 alleles (A, C, E) or AlphaFold 3 models of 190 alleles, with one structure per allele (B, D, F). Red triangles indicate canine DLA alleles, yellow triangles indicate non-human primate MHC-I alleles and green triangles indicate other non-human MHC-I alleles. (A, B) Root-mean-square deviation (RMSD) between heavy-atom centroids at the union of peptide-contacting MHC-I positions after structural superposition. (C, D) Mean residue-wise cosine distance between ESM3 embeddings at those positions. The union of peptide-contacting positions was defined separately for the experimental and predicted structure sets. (E, F) Normalized Frobenius distance between topological feature vectors derived from the eigenvalue statistic for the interface between the MHC-I heavy chain and peptide residues P2 and PΩ. For experimental structures, the distance between two alleles was calculated by their respective structures. Rows and columns were ordered by average-linkage hierarchical clustering.

In the experimental structure dataset, both centroid RMSD and ESM3 embeddings recovered several established human HLA-I supertype relationships, with overall supertype dendrogram purities of 0.408 and 0.489, respectively. When the analysis was restricted to the 25 alleles represented by at least three distinct peptide ligands, dendrogram purity increased to 0.592 and 0.558, respectively. However, non-human MHC-I alleles remained predominantly separated from HLA-I alleles. Supertype-associated clusters were also observed in the AlphaFold 3 models, in which the A01, A03, B27 and B44 groups were not clearly resolved. Across the 190 alleles, supertype dendrogram purity for centroid RMSD (0.376) and ESM3 embeddings (0.431) remained within the range observed for sequence-based representations (0.374–0.434).

Topology-based representations showed a different pattern. In the experimental structure dataset, MHC-I alleles from different species were distributed across topology-defined clusters corresponding to their motif-based assignments rather than remaining separated by species (Fig. 6E). Overall supertype dendrogram purity was 0.595 and increased to 0.782 when the analysis was restricted to alleles represented by at least three distinct peptide ligands. Among 7 non-human alleles with an available motif-group assignment, 5 were assigned to the corresponding supertype-related topology cluster. H-2D^b^ and H-2K^b^ were the exceptions, whereas DLA-88*001:04 was excluded from this comparison because no allele-specific immunopeptidomic motif was available.

A similar cross-species organization was recovered from the AlphaFold 3 models (Fig. 6F). Among 34 non-human alleles with motif-based assignments, 27 (79.4%) were assigned to the corresponding topology-defined groups. Across the 190 alleles, topology-based clustering yielded an overall supertype dendrogram purity of 0.801. Higher purity than that of sequence-based representations was observed for multiple supertypes, including A01 (0.966 versus 0.318), B27 (0.762 versus 0.403) and B44 (0.917 versus 0.505), using the highest purity across the eight sequence-based representations for comparison.

To assess whether the topology-based assignments depended on the single ligand selected for each allele, we generated additional AlphaFold 3 models using up to 50 immunopeptidomics-supported ligands per allele. At the allele level, 21 of 34 non-human alleles showed motif-consistent topology assignments in the expanded ligand set. Overall supertype dendrogram purity was 0.614, remaining higher than that of sequence-, RMSD- and ESM3-based representations evaluated across the same allele set.

### Dog and human MHC-I molecules share cleavage-context signatures

In addition to MHC-I binding specificity, immunopeptide generation is influenced by upstream proteolytic processing. To compare antigen-processing-associated sequence features between humans and dogs, we selected two LC–MS/MS-based MHC-I ligand-elution immunopeptidomics datasets, comprising 21,813 eluted peptides from a human mucosal melanoma sample^45^ and 7,186 eluted peptides from a canine oral melanoma sample^37^. For each peptide, we extracted the three N-terminal upstream residues and three C-terminal downstream residues from its source protein and compared their frequencies with those in a proteome-derived background matched for peptide-terminal composition. Changes in amino acid frequency relative to the background were then calculated at each position to characterize cleavage-context signatures surrounding the immunopeptide boundaries^46^ (Fig. 7A).

**Figure 7.**
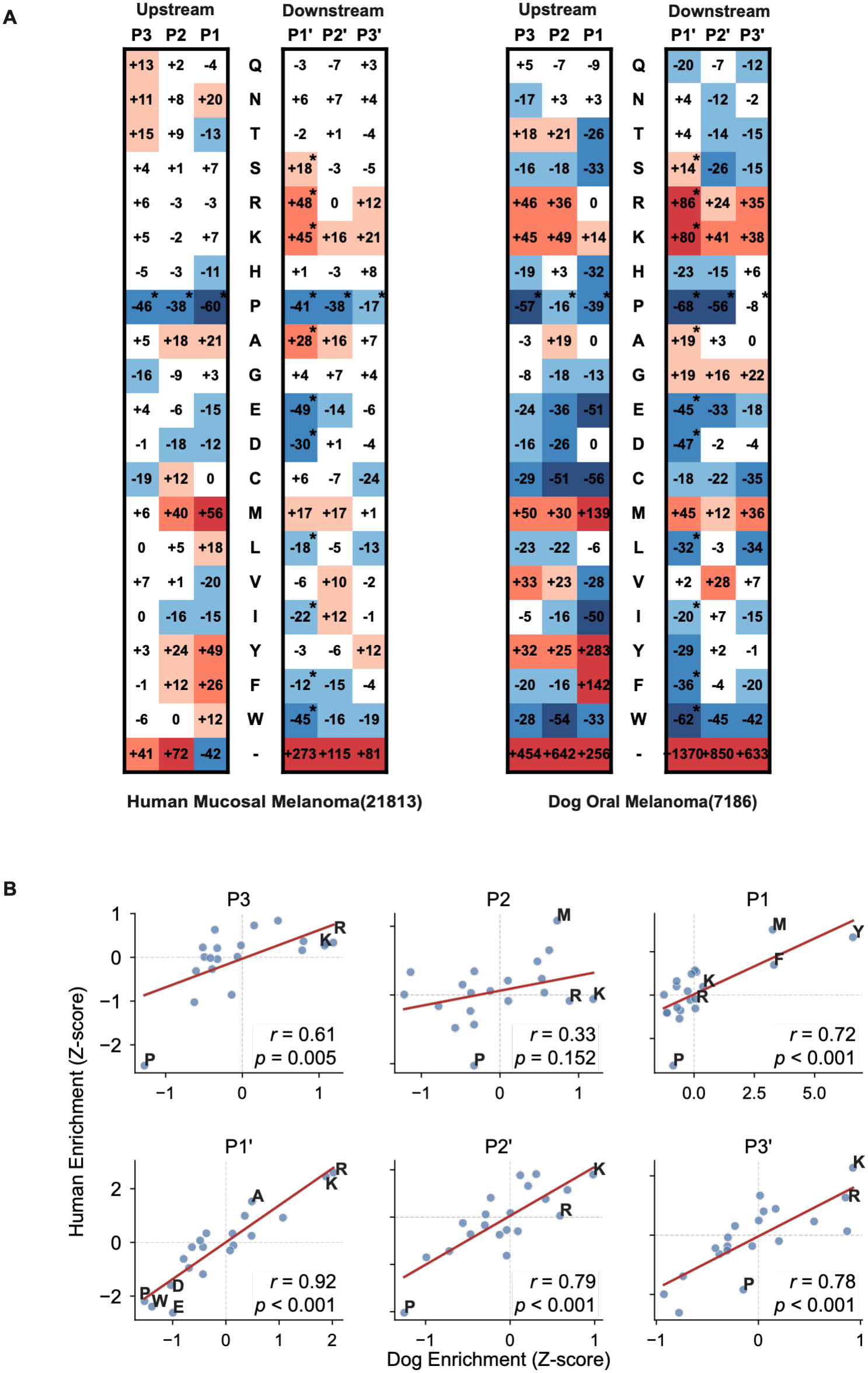
Comparison of cleavage signatures between humans and dogs. (A) Heatmap comparing the cleavage context of immunopeptides derived from similar cancer tissues in humans and dogs. The plot shows the percentage change in amino acid frequency at the three upstream and three downstream positions of the source protein sequence. Colors indicate the direction of change, with red indicating enrichment and blue indicating relative depletion. Asterisks indicate amino acid-position patterns that were consistently and significantly enriched or depleted across published human cancer datasets, irrespective of IFN-γ treatment^8^. (B) Correlation analysis of cleavage contexts between humans and dogs across the three upstream and three downstream positions. After Z-score normalization of the two datasets, Pearson correlation coefficients and corresponding p-values were calculated for amino acid frequencies at each position. Amino acids deviating by more than 1.5 standard deviations from the mean were marked.

Human and canine immunopeptidomes exhibited several concordant amino acid preferences around the peptide boundaries, with the greatest similarity observed at the C-terminal downstream positions. A, K, S and R were enriched at one or more downstream positions. Peptides whose boundaries coincided with the N or C terminus of the source protein, denoted by “–”, were also overrepresented at the corresponding flanking positions. P was depleted at both peptide boundaries in both datasets, whereas the acidic residues D and E and several hydrophobic residues, including I, L, F and W, occurred less frequently at downstream positions in the human immunopeptidome. These concordant amino acid–position patterns were consistent with those reported in previous human cancer immunopeptidomics studies^8^.

Although most features changed in the same direction in humans and dogs, the canine dataset generally showed larger changes in magnitude. Because the canine dataset contained fewer eluted peptides, these differences may partly reflect greater sampling variability rather than stronger biological preferences (Fig. 7A).

Position-specific correlation analysis further showed significant positive correlations between the human and canine cleavage-context profiles at five of the six flanking positions (Fig. 7B). The C-terminal downstream positions showed the strongest and most consistent cross-species correlations, with Pearson r values of 0.92, 0.79 and 0.78 at P1′, P2′ and P3′, respectively (all P < 0.001). By comparison, correlations at the N-terminal upstream positions were more variable. P1 and P3 showed moderate-to-strong correlations (r = 0.72, P < 0.001 and r = 0.61, P = 0.005, respectively), whereas the correlation at P2 was weaker and did not reach statistical significance (r = 0.33, P = 0.152). Among residues, K and R showed concordant enrichment at the C-terminal downstream positions in both species, whereas prominent deviations at the N-terminal upstream positions were more dispersed in both residue identity and direction.

These results indicate that human and canine immunopeptides share relatively conserved C-terminal downstream sequence contexts, whereas the upstream sequence features of their final N termini may be influenced by additional processing steps. The weaker N-terminal correspondence is consistent with post-proteasomal N-terminal trimming, including trimming by endoplasmic reticulum aminopeptidases, because the N terminus of the final MHC-I ligand does not necessarily correspond to the initial proteolytic cleavage site^21,47,48^. By contrast, C-terminal flanking sequences may more directly retain sequence features associated with the cleavage event that generated the presented peptide.

## Discussion

MHC-I alleles from different species shared peptide-binding motif features despite substantial differences in sequence. The sequence-based representations tested here primarily grouped alleles by species and locus, whereas the topology of the peptide–MHC interface more closely matched the motif-defined groups across species. These comparisons were made possible by systematic curation of public peptide data and the integration of published and in-house canine immunopeptidomics data, which together provided allele-resolved motifs for 14 DLA-88 alleles.

MHC-I supertypes are generally defined by shared peptide-binding specificities across different alleles^44^. The distribution of canine and other non-human alleles across multiple HLA-I supertype-related groups suggests that MHC-I alleles from different species can share position-specific physicochemical preferences, particularly at peptide anchor positions. Nevertheless, we observed fine-scale variation within individual groups in the use of specific anchor residues, secondary anchor positions and the strength of residue preferences. The motif-based grouping of some alleles was also not fully concordant with previously reported supertype annotations. For example, some alleles previously assigned to B58 or B62 grouped with A01 alleles in our analysis. They shared broad preferences at P2 and PΩ with A01 alleles but differed in the identity or strength of their preferred residues. The clustering of some HLA-C and HLA-B alleles further indicates that motif-defined binding similarity is not strictly constrained by conventional HLA loci or previously assigned classification labels. The groups identified here describe similarities among observed ligand motifs and do not redefine established human supertypes.

Unlike the motif-based analysis, sequence-based clustering primarily reflected species and locus and did not fully reproduce the cross-species motif groups. This remained the case when comparisons were restricted to the NetMHCpan, DIVAA or DIVAA–contact position sets. The result concerns the sequence similarity measures tested here; it does not imply that peptide-binding specificity is independent of MHC-I sequence.

Heavy-atom centroid RMSD and ESM3 embeddings at peptide-contacting MHC-I positions recovered several human supertype-related groups, particularly in the experimental structures, but most non-human alleles still clustered separately from HLA-I. Thus, these representations captured some structural correspondence associated with peptide-binding specificity, while retaining a strong species-associated signal. By contrast, the topological representation of the interface between the MHC-I heavy chain and peptide residues P2 and PΩ showed closer agreement with motif-defined groups across species in both experimental and AlphaFold 3 structures. Unlike RMSD and residue-level embeddings, this representation describes the spatial organization of non-covalent interactions between the peptide anchors and the MHC-I groove across multiple distance scales. The closer correspondence with ligand motifs therefore suggests that different MHC-I alleles can form similar local interface environments for accommodating peptides with related anchor preferences.

Using multiple ligands per allele preserved the motif-consistent grouping for 21 of 34 non-human alleles, indicating that the observed correspondence was not restricted to a single representative peptide, although it was not consistent across all alleles. The experimental structures predicted structures and multi-ligand analyses support peptide–MHC interface topology as a structural representation of cross-species similarities in peptide-binding preferences.

Whereas the structure-based analyses addressed peptide-binding preferences, a separate analysis examined the sequence context of presented peptides. Comparison of one human and one canine melanoma immunopeptidome revealed similarities in cleavage-context features beyond MHC-I binding. Cross-species correlations were strongest at positions downstream of the peptide C terminus and weaker at positions upstream of the N terminus, consistent with the asymmetry of MHC-I antigen processing. However, because the analysis included only one sample from each species, the observed patterns may be influenced by individual-, tumor- or study-specific factors and cannot yet be generalized to the species level. Moreover, the final immunopeptidome is shaped by multiple processes, including protein degradation, peptide transport, aminopeptidase trimming, MHC-I binding stability and mass spectrometric detection. The cleavage-context signatures observed here therefore describe the sequence environments of the ultimately presented peptides and should not be interpreted as direct evidence of shared proteasomal cleavage specificity between the two species.

Our principal comparisons were restricted to 9-mer ligands, and the available immunopeptidomes and experimental structures did not cover MHC-I diversity evenly across species. In dogs, the reference motifs cover a subset of DLA-88 alleles and do not establish whether the same patterns extend to other DLA-I loci. Some assignments from multiallelic canine immunopeptidomes differed from those previously reported^37^. These assignments represent alternative interpretations supported by multiple sources of evidence, but they still require confirmation in monoallelic systems or direct binding assays. The clustering analysis itself has methodological limitations. Grouping amino acids into physicochemical categories facilitates the detection of similar chemical preferences produced by different residues but may obscure biologically meaningful differences between specific amino acids. The resulting groups also depend on feature selection, distance definitions and clustering choices. As for structure analysis, experimental pMHC-I structures were unevenly distributed across species, alleles and peptide ligands, and therefore represented only a subset of the motif-defined groups. AlphaFold 3 expanded the structural coverage, and the multi-ligand supported the peptide dependence of the predicted interface topologies; nevertheless, these predictions remain model-derived and require validation as additional experimental structures become available. Furthermore, the topological analysis focused on the interaction of P2 and PΩ with the MHC-I heavy chain. This design directly examined the primary anchor positions underlying the motif groups but did not capture contributions from secondary anchors, central peptide conformations, β2-microglobulin or conformational dynamics.

Together, these findings provide a molecular framework for comparing MHC-I peptide presentation across species and support the use of dogs with naturally occurring cancers in translational studies of antigen-specific immunotherapy.

## Materials and Methods

### Data curation

MHC-I immunopeptidomics data were downloaded from the IEDB release dated 19 February 2025. In addition, 162 monoallelic datasets were obtained from a previously published study^19^.

MHC-I records assigned at either two- or four-digit allele resolution were retained for quality control. Peptides containing non-canonical amino acid characters or post-translational modifications were removed, as were records annotated as negative in the Qualitative Measurement field and records assigned to mutant MHC-I molecules.

At the study level, the proportion of 9-mer peptides was calculated for each submission ID. The local minimum between the two modes, corresponding to a 9-mer proportion of 32%, was used as the cutoff. Based on this criterion, only studies meeting all of the following requirements were retained: (1) a total of at least 20 peptide records per study; (2) 9-mers representing the most abundant peptide length within the study; and (3) a 9-mer proportion greater than the empirical threshold of 32%.

Subsequently, the original publications linked to each study were manually reviewed, and studies employing special experimental designs that might substantially alter the composition of naturally presented MHC-I ligands were excluded. The filtered datasets were then used for downstream analyses.

The data were then merged by allele, and redundant peptides were removed within each allele.

### Motif deconvolution and motif-level quality control

Peptides associated with each allele were stratified by length from 8 to 14 residues, and allele–length datasets containing at least 50 peptides were analyzed separately using GibbsCluster-2.0^34^ for motif deconvolution. For each dataset, solutions with 1 to 8 clusters were tested, and the solution with the highest final average KLD was selected after excluding solutions containing clusters with fewer than 10 peptides or a KLD below 1. The selected cluster number was used to compare motif complexity across peptide lengths. Manual motif-level quality control and subsequent cross-species analyses were restricted to the 9-mer datasets.

The resulting allele-specific motifs were then subjected to further manual quality control based on three criteria: (1) whether the motif displayed canonical MHC-I anchor features, particularly at P2 and P9; (2) whether the motif was consistent with previously reported monoallelic motif logos^8^; and (3) for peptides with lysine or arginine at the C-terminal anchor position (P9), whether the observed pattern was potentially attributable to tryptic contamination.

### Genotyping and peptide-to-allele assignment in multiallelic canine samples

Genotyping was performed on available blood, tumor and other tissue samples from six dogs with cancer, as well as the canine-derived cell line. MHC-I genotypes were determined by both RNA-seq (via KPR^40^) and Sanger sequencing. Genotype calls from the two methods and available tissue sources were compared and jointly used to define the candidate DLA-I allele set for each sample.

Nano LC-MS/MS immunopeptidomics data were generated by the Hildebrand laboratory from samples from the six dogs with cancer and the canine-derived cell line. Eluted peptides were matched against an integrated canine reference proteome database constructed from CanFam1–6 and canine protein entries from UniProt (taxon ID: 9615).

Peptides were analyzed separately by length, and peptide-to-allele assignments were restricted to the candidate alleles identified by genotyping. Assignments were determined by integrating binding predictions from NetMHCpan-4.2^39^ with motif deconvolution results from GibbsCluster-2.0^34^. When the two methods yielded concordant assignments, that assignment was accepted. Discordant assignments were further evaluated using MixMHCp^32^ from AlphaFold 3-derived pMHC-I structures^41^ . For unresolved peptides subjected to structural analysis, the allele with the lowest calculated interaction energy was selected.

### Cross-species clustering of human and canine MHC-I peptide-binding motifs

Cross-species motif clustering included MHC-I allele-specific peptide sets containing at least 50 quality-controlled 9-mer peptides set established above. For each allele, position-specific physicochemical profiles were constructed based on Grantham amino acid properties^43^. Highly variable features were retained for downstream analysis.

Within the selected feature space, pairwise Pearson correlation coefficients and corresponding *P* values were calculated between alleles. Multiple-testing correction was performed using the Benjamini–Hochberg procedure. Hierarchical clustering was performed using average linkage with a distance metric defined as (1 − Pearson correlation). Correlations meeting the empirically determined threshold of *q* < 0.05 were annotated in the heatmap.

Initial groups were identified by jointly considering the dendrogram topology, blocks of significant pairwise correlations and shared anchor preferences. The resulting groups were annotated by comparison with previously reported HLA-I supertype assignments^44^.

### Sequence clustering of MHC-I alleles

Sequence analysis was restricted to alleles included in the motif-based analysis for which an unambiguous allele-specific sequence could be resolved across the aligned MHC-I α1–α2 domains. Sequences were aligned to HLA-A*02:01 using global pairwise alignment implemented in Biopython 1.85 (Bio.Align.PairwiseAligner), with the BLOSUM62 substitution matrix, a gap-opening score of −11, a gap-extension score of −1 and no terminal-gap penalties and represented by 182 aligned positions. Four position sets were evaluated: the complete 182-residue α1–α2 domains; the previously defined 34-residue NetMHCpan pseudosequence^39^; 61 DIVAA positions obtained from a previous study^16^; and 27 positions shared between the DIVAA set and a structure-derived set of peptide-contacting MHC-I residues. The published NetMHCpan and DIVAA positions were mapped to the common 182-position alignment.

The structure-derived contact set was obtained from the quality-controlled experimental pMHC-I structures described below. An MHC-I residue was defined as peptide-contacting if at least one of its heavy atoms was located within 4 Å of any peptide heavy atom. Contacting residues were mapped to the common α1–α2-domain alignment, and the union of positions observed across the retained structures was intersected with the 61 DIVAA positions, yielding 27 DIVAA–contact positions.

For each position set, raw pairwise sequence scores, *s_i_*_j_, were calculated using the BLOSUM62 substitution matrix across corresponding aligned positions. The resulting scores were normalized by the mean of the two self-comparison scores, *S_i_*_j_ = 2*s_i_*_j_/(*s_ii_* + *s*_jj_), so that a sequence compared with itself scores 1, and converted to distances as *D_i_*_j_ = 1 − *S_i_*_j_. For the physicochemical analysis, each residue was represented by ten Kidera factors^49^ and three principal components^50^ summarizing amino acid physicochemical properties. The position-specific features across each position set were combined for each allele, and pairwise Euclidean distances were calculated^8^. For visualization, distances were converted to scaled similarities as 1 − *D*/*D*_max_, where *D*_max_ was the maximum pairwise distance for the corresponding position set. Hierarchical clustering was performed using average linkage for both analyses, and the resulting allele relationships were visualized as heatmaps.

Agreement between the sequence-derived dendrograms and locus or motif-group labels was quantified using dendrogram purity. Purity was calculated directly from the same average-linkage dendrograms shown in the clustered heatmaps; the trees were neither re-clustered nor cut at any height. Before each evaluation, the tree was pruned to the relevant labeled allele set, thereby excluding all other alleles from the calculation. For each pair of alleles sharing a label, the smallest subtree containing both—their lowest common ancestor—was identified, and its purity was defined as the proportion of descendant leaves carrying that label. Dendrogram purity^51^ was calculated as the mean purity across all allele pairs sharing a label and therefore represents a pair-count-weighted average across labels.

### Curation and quality control of experimental pMHC-I structures

Experimentally determined pMHC-I structures were retrieved from the Protein Data Bank (PDB). A pMHC-I instance was defined as one MHC-I heavy chain paired with one peptide chain. Structure resolution and Wilson B factors were obtained from the corresponding PDB entries, and residue-level real-space R-value Z-scores (RSRZ) were obtained from the wwPDB validation reports.

Candidate structures were restricted to alleles included in the cross-species analysis. Entries lacking a defined experimental method were removed. Structures were required to match the allele-specific reference sequence exactly at MHC-I positions 2–182 and contain complete coordinates for these residues and all peptide residues. Structures were subsequently required to have a resolution of ≤3.7 Å. X-ray structures were additionally required to have a Wilson B factor of ≤90 Å² and no more than 12 MHC-I residues with RSRZ > 2. Quality thresholds were determined empirically from the distributions of structural quality metrics.

Redundant instances were grouped by allele and peptide sequence, and one representative was retained for each allele–peptide pair. Representatives were selected based on structural quality, prioritizing residue-level fit, resolution and Wilson B factors. Retained structures were also required to contain at least one MHC-I atom within 12 Å of a peptide atom.

Comparisons between structural and motif-defined relationships were restricted to alleles with curated immunopeptidomics-derived motif assignments. Structures lacking a motif assignment could be retained for visualization but were excluded from quantitative analyses of motif-group concordance.

### AlphaFold 3 prediction of pMHC-I complexes

Each pMHC-I complex was modelled as a three-chain assembly comprising the MHC-I heavy-chain α1–α3 ectodomain, the corresponding β2-microglobulin sequence and a 9-mer peptide. For the single-ligand structural comparison, one immunopeptidomics-supported peptide was selected to represent its motif, prioritizing peptides carrying the dominant anchor residues.

To assess robustness across ligands, up to 50 experimentally observed 9-mer ligands were additionally sampled per allele; all available ligands were retained for alleles represented by fewer than 50 peptides.

Structure prediction was performed using AlphaFold 3^41^ v3.0.4. Multiple-sequence alignments and structural templates were reused across all peptide complexes containing the same allele. Peptide chains were supplied without alignments or templates. Ten diffusion samples were generated for each complex using one model seed. No structural relaxation or energy minimization was applied. For downstream structural analyses, the conformation with the highest MHC–peptide interface predicted TM-score (ipTM) was selected for each complex.

### Structure-based representations and clustering of pMHC-I complexes

#### Structure datasets

Three pMHC-I structure datasets were analyzed. These included the quality-controlled experimental structures and the single- and multi-peptide datasets generated using AlphaFold 3, as described above.

#### RMSD at peptide-contacting positions

For each structure, MHC-I residues were mapped to the common HLA-I α1–α2-domain numbering. A residue was defined as peptide-contacting when at least one of its heavy atoms was located within 4Å of any peptide heavy atom. The union of peptide-contacting positions was determined separately for the experimental and predicted structure datasets.

Each residue was represented by the centroid of its heavy-atom coordinates. Pairs of structures were superposed at their shared contact-union positions using the Kabsch algorithm, and the root mean square deviation between the corresponding centroids was used as the structural distance.

#### ESM3 representations

The aligned MHC-I α1–α2 domain of each structure was encoded using ESM3 (esm3-sm-open-v1) without model training or fine-tuning. The primary analysis used the joint sequence-and-structure representation. Residue-level embeddings were extracted from the final hidden states after removal of the beginning- and end-of-sequence tokens and mapped to the common MHC-I alignment.

Pairwise distances were calculated over the union of peptide-contacting positions as the mean position-specific cosine distance between residue embeddings.

#### Topological representations of the peptide–MHC-I interface

Topological features of the peptide–MHC-I interface were calculated using the persistent-Laplacian representation^52^. The ligand representation was restricted to the peptide anchor residues, whereas the full-atom MHC-I heavy chain was used as the receptor. Persistent-Laplacian features were calculated for combinations of protein and ligand atom-element sets across multiple filtration distances. Highly variable topological features were selected and standardized within each structure dataset. Pairwise topological distances were calculated using normalized Frobenius distance, with the maximum-eigenvalue statistic used for the primary analysis.

#### Allele-level aggregation and clustering

For the predicted multi-peptide dataset, distances were calculated between allele-level centroids of the topological feature vectors.

### Cleavage analysis

LC–MS/MS-based MHC-I ligand-elution data were obtained from previously published human mucosal melanoma^45^ and canine oral melanoma immunopeptidomics studies^37^. For each peptide, the three amino acids upstream and the three amino acids downstream of its source sequence were extracted as the cleavage context.

For each observed peptide, 100 background peptides were randomly sampled from the reference proteome and matched according to their first two and last two amino acids to control for terminal sequence composition bias. Amino acid frequencies at each upstream and downstream position were then calculated separately for the authentic peptide set and the background peptide set. Based on the difference between observed and background frequencies, the percentage change in amino acid frequency was further calculated at each position to quantify the sequence specificity of proteasomal cleavage sites. This metric was calculated as (authentic peptide frequency - background frequency) / background frequency. Positive values indicate enrichment of a given amino acid at a given position, suggesting preferential cleavage, whereas negative values indicate depletion, suggesting relative avoidance^53^.

The two datasets were subsequently normalized by Z-score transformation. Pearson correlation coefficients and corresponding *P* values were then calculated for amino acid frequencies at each position.

## Data Availability

Publicly available human and canine MHC-I-associated peptide data were obtained from the Immune Epitope Database (IEDB; release dated 19 February 2025) and from the published studies cited in the Methods. The previously generated canine immunopeptidomics data reanalyzed in this study were obtained from the ProteomeXchange Consortium via the PRIDE partner repository under accession PXD074485. Previously published immunopeptidomics datasets analyzed in this study are available under the accession numbers reported in their original publications.

## Acknowledgements

We thank the Georgia Advanced Computing Resource Center (GACRC) for supporting this work. This work was supported by the National Institutes of Health (NIH) under grants R01CA252713, R01CA314296, and R01AI164266.

## Author Contributions

All authors conducted the analysis, wrote, and approved the manuscript.

